# Methamphetamine acute exposure induces mitochondrial fragmentation in ventral tegmental area dopamine neurons

**DOI:** 10.64898/2026.11.25.769236

**Authors:** Ajaykiran Mallavarapu, Charvi Vukanti, Umaiza Faruqui, Victor Leo, Sergio Dominguez-Lopez

## Abstract

Methamphetamine (METH) is a potent psychostimulant that primarily acts on the dopaminergic system and has strong reinforcing effects. It also induces oxidative stress, impairs mitochondrial function, and causes neurotoxicity at high doses. We previously showed that long-term METH self-administration increases mitochondrial respiratory metabolism and reduces antioxidant capacity in the mesolimbic dopaminergic circuit. However, the effects of METH exposure on mitochondrial structure in dopamine neurons remained unexplored. Here, we examine the acute effects of METH on mitochondrial morphology using a methodology that combines classical immunofluorescence labeling with advanced computational clearing methods and quantitative morphometric analysis. We administered acute METH treatments to mice at doses known to produce stimulant (3 mg/kg) or neurotoxic (20 mg/kg) effects. One week later, quantitative morphological analysis showed that neurotoxic METH exposure increased mitochondrial fragmentation in tyrosine hydroxylase (TH)-positive dopaminergic neurons, significantly reducing mitochondrial size and length while increasing estimated roundness. By contrast, NeuN-labeled non-dopaminergic VTA neurons showed no changes in mitochondrial morphology, suggesting that acute susceptibility to METH-induced mitochondrial fragmentation is cell-type-specific in dopamine neurons. In addition, dopamine neuron size decreased, particularly after the neurotoxic METH dose. Our findings shed light on the lasting effects of METH exposure on mitochondrial structure and can help explain the early mechanisms underlying mitochondrial functional changes in VTA dopamine neurons.

## INTRODUCTION

Methamphetamine (METH) is a highly addictive psychostimulant that acts primarily through the mesolimbic dopamine pathway ^1^. This circuit runs from dopamine neuron cell bodies in the midbrain ventral tegmental area (VTA) to axon terminals in the nucleus accumbens (NAc) of the striatum. Because METH is structurally similar to dopamine, it enters dopamine neurons through the dopamine transporter (DAT) and reverses its function, forcing dopamine into the extracellular space ^2,3^. This dopamine efflux, particularly in the NAc, is associated with METH’s reinforcing effects. However, METH can also be neurotoxic, causing loss of dopaminergic axon terminals in the striatum ^4^. Within the neuron, METH disrupts vesicular monoamine transporter (VMAT2) activity, allowing dopamine to leak uncontrollably into the cytosol, where it auto-oxidizes into toxic byproducts such as DOPAL and dopamine quinone ^5,6^. METH also inhibits monoamine oxidase activity, increases reactive oxygen species (ROS), impairing intracellular functions, and damaging mitochondria ^7^.

We previously reported that chronic METH self-administration in mice increases oxidative stress along the mesolimbic pathway, as evidenced by depleted glutathione in the NAc, and increases mitochondrial respiratory metabolism in the NAc and VTA. ^8^. Other studies suggest that METH-related mitochondrial dysfunction involves alterations in mitochondrial content and structure. In cultured rat hippocampal neural progenitors, METH-induced ROS formation increased the percent of cells with fragmented mitochondria, disrupted calcium homeostasis, triggered caspase-mediated apoptosis, and halted proliferation ^9^. In PC12 cells, Lenzi et al. quantified METH’s effects on mitochondrial morphology and found that METH alters mitochondrial density and size in a dose-dependent manner and produced ultrastructural damage to the mitochondrial cristae and membrane ^10^. Markers of mitochondrial fission and cell death were also found elevated in the prefrontal cortex of individuals with a history of chronic METH use and in rats given a long METH regimen ^11^. Although METH can affect other neuronal populations by diverse mechanisms ^12^, its oxidative damage in dopamine neurons largely depends on DAT-mediated uptake and the subsequent release of dopamine from synaptic vesicles ^13^, a highly localized process. Indeed, a recent study showed that chronic methamphetamine administration in mice increases mitochondrial density in substantia nigra dopamine neurons ^14^. However, whether METH changes mitochondrial morphology in dopamine neurons remained unknown.

To address this gap, we examined how acute METH administration in mice affects mitochondrial morphology in VTA dopamine neurons. We targeted the Translocase of Outer Mitochondrial Membrane 20 (TOM20), an import receptor ubiquitously localized to the outer mitochondrial membrane, as our morphological marker for fluorescent immunolabeling ^15,16^. We analyzed changes in mitochondrial size, length, diameter, area, and roundness by comparing dopamine and non-dopamine neurons in the mouse VTA at a dose that produces behavioral activation versus one that causes neurotoxic effects.

## MATERIAL AND METHODS

### Animal Subjects

We used adult (8-12 weeks old) male and female DBA/2J mice from our in-house colony. We purchased the colony founders from Jackson Labs (Bar Harbor, ME). We maintained the mice on a reversed 12-hour light/dark cycle (lights off at 9 AM) with ad libitum access to food and water.

### Drugs

METH hydrochloride was generously provided by the NIDA drug supply program and was dissolved in 0.9% sterile USP saline (Fresenius Kabi, Lake Zurich, IL).

### Treatments

Mice were randomly assigned to one of three intraperitoneal (IP) injection treatment groups (n = 6 per treatment, 3 males and 3 females): a saline control group, a psychostimulant dose group, and a neurotoxic dose group. Animals in the psychostimulant dose group received two IP injections of 1.5 mg/kg METH, spaced three hours apart, for a cumulative dose of 3 mg/kg. Animals in the neurotoxic dose group received two IP injections of 10 mg/kg METH, spaced three hours apart, for a cumulative dose of 20 mg/kg. Animals in the control group received two IP injections of saline, spaced three hours apart. All treatments were prepared in 0.1 mL volumes based on the average mouse weight (30 g), with volumes adjusted for each mouse’s body weight. After drug administration, animals were kept in their home cages and holding room for seven days before tissue collection.

### Perfusion and Tissue Preparation

One week after treatment, the mice were euthanized with isoflurane (5%, Vet One, Boise, ID) and immediately perfused via cardiac puncture of the left ventricle with ice-cold phosphate-buffered saline (PBS), followed by 4% paraformaldehyde (PFA; Electron Microscopy Science, Hatfield, PA). We quickly extracted the brains and post-fixed them in 4% PFA overnight. Afterward, we immersed the brains in a 30% sucrose solution for 3 days to cryoprotect them. We then flash-froze the brains and embedded them in optimal Cutting Temperature (OCT) compound (SciGen, Houston, TX) using dry-ice-cold isopentane (Sigma-Aldrich, St. Louis, MO). We stored the frozen brains at -80 °C until sectioning at 40 μm thickness using a CM3050 S cryostat (Leica Biosystems, Deer Park, IL). We collected all sections in PBS buffer.

### Immunohistochemistry

We performed free-floating immunohistochemical labeling in well plates on an orbital shaker. We first incubated midbrain sections in a blocking solution of 1.2% cold-water fish gelatine (Sigma-Aldrich, St. Louis, MO), 10% normal donkey serum (Jackson ImmunoResearch, West Grove, PA), and 0.3% Triton X-100 (Perkin Elmer, Shelton, CT) in PBS for 4 hours. Following blocking, sections were incubated with primary antibodies overnight. We used a triple-sequence labeling strategy to identify dopaminergic neurons, mitochondria, and non-specific neurons. Primary antibodies used were chicken anti-tyrosine hydroxylase (TH) (1:1000 dilution, AB9702, EMD Millipore, Temecula, CA) to selectively identify dopaminergic neurons in the VTA, rabbit anti-TOM20 (1:1000 dilution, MA5-34964, Invitrogen, Rockford, IL) to label the outer mitochondrial membrane, and goat anti-NeuN (1:1000 dilution, PA5-143586, Invitrogen, Waltham, MA) to label unspecific neuronal populations. After the initial incubation and washing, we incubated the sections with secondary antibodies for two hours. These antibodies included donkey anti-rabbit Alexa Fluor 488 (711-545-152, Jackson ImmunoResearch, West Grove, PA), which targeted TOM20, donkey anti-chicken Alexa Fluor 647 (703-605-115, Jackson ImmunoResearch, West Grove, PA) for TH, and donkey anti-goat Alexa Fluor 546 (A-11056, Invitrogen, Rockford, IL) for NeuN. We carefully mounted VTA sections onto glass slides and cover-slipped them with Fluoromount-G mounting medium (SouthernBiotech, Birmingham, AL).

### Image Acquisition and Processing

We acquired widefield fluorescence images on an upright Leica DM6 B Thunder Imaging System (Leica Microsystems, Germany). We acquired high-resolution images at 100× magnification under oil immersion and collected 0.3 µm z-stacks using Leica digital tissue clearing and deconvolution. To ensure unbiased quantification, we systematically post-processed images by removing background, enhancing contrast, and applying a threshold kept strictly constant across all treatment-group images.

### Sampling Strategy and Morphological Analysis

We quantified mitochondrial morphology using Leica LASX software suite (Leica Microsystems, Germany). We selected a single z-stack for analysis based on the focal plane at which the neuronal cytoplasm and nucleus reached their maximum diameter. We applied a measurement frame to these selected neurons. To isolate intracellularly labeled mitochondria (TOM-20 immunoreactivity) and exclude surrounding mitochondria, we used a binary image-editing tool to manually remove any extracellular mitochondria that contacted the measurement frame. For dopamine neurons (TH+, NeuN+), 35 neurons per mouse were analyzed across 3 VTA brain sections, yielding 210 neurons per treatment group. Because of their relative sparsity, we analyzed 10 non-dopaminergic (TH-, NeuN+) neurons per animal across 3 brain sections, resulting in 60 non-dopaminergic neurons per treatment group. Across both cell types, we analyzed an average of 30 mitochondria per selected neuron.

### Neuronal Soma Morphological Analysis

In addition to mitochondrial morphology, we estimated dopamine neuron size and somatic morphology. We applied a consistent fluorescence intensity threshold across all treatment-group images to generate a binary mask covering the entire neuronal soma. From this binary image, the Leica LAS X software suite extracted two-dimensional soma area (µm^2^) and roundness for each individual dopamine neuron. We analyzed 398 dopamine neurons from the same experimental groups described above (saline n = 131, 3 mg/kg n = 127, and 20 mg/kg n = 140).

### Statistical Analysis

Our imaging analysis pipeline extracted five morphological parameters, including area (µm^2^), length (µm), width (µm), perimeter (µm), and roundness. We also measured the area (µm^2^) and roundness of the dopamine neuron soma. Two investigators performed the morphological analysis and were blinded to treatment. We included only mitochondria detected within the lateral (x,y) resolution limits of our microscope system (> 0.22 µm). Statistical analyses were conducted in SigmaPlot V16 (Grafiti Software, Palo Alto, CA). We reduced mitochondria morphometric data to a per-cell average and compared treatment groups, sexes, and cell types using two-way ANOVAs with Bonferroni post hoc tests. We considered p < 0.05 significant.

## RESULTS

This study examined the impact of acute systemic METH exposure on VTA neurons using a morphometric analysis. We labeled the mitochondrial outer membrane with an antibody against TOM20, enabling imaging of mitochondrial structure independent of functional state. We collected VTA tissue from male and female mice given saline or METH at cumulative doses of 3 mg/kg or 20 mg/kg and compared dopamine and non-dopamine neuronal populations.

### Acute Methamphetamine Exposure Induces Dose- and Sex-Dependent Morphological Alterations of VTA Dopaminergic Mitochondria

We first examined mitochondrial area as a reference for broader METH-induced changes in mitochondrial size in VTA dopamine neurons. METH administration decreased mitochondrial size in dopamine neurons in a dose-dependent manner (F(2, 624) = 28.68, p < 0.001, Figure 1A). Cumulative doses of 20 mg/kg and 3 mg/kg reduced mitochondrial area compared with saline-treated controls (p < 0.001 and p < 0.05, respectively). Overall, dopamine neurons from female mice had smaller mitochondria than those from males (F(1, 624) = 19.42, p < 0.001), but we found no treatment-by-sex interaction (F(2, 624) = 2.05, p = 0.129).

**Figure 1.**
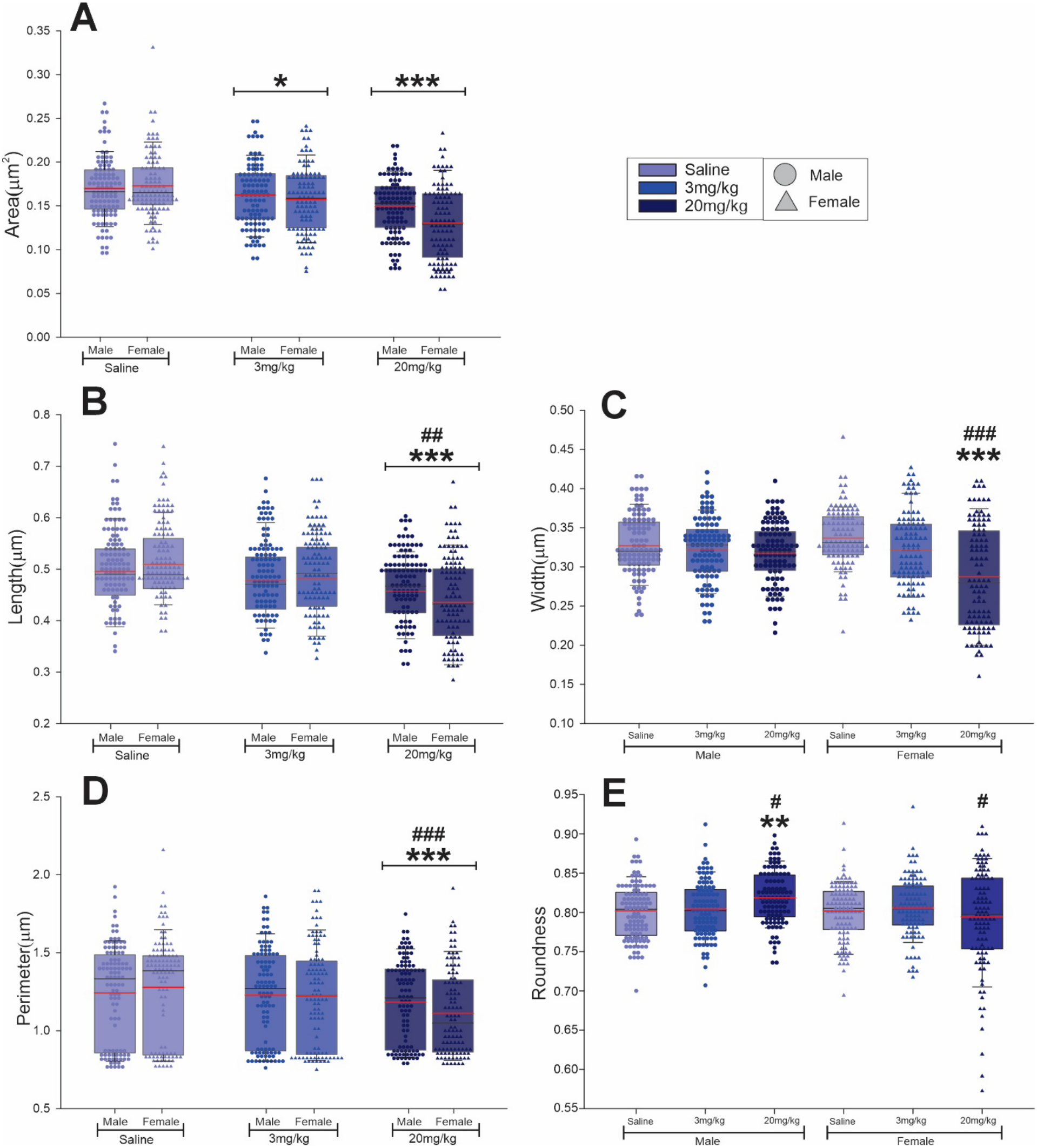
Methamphetamine (METH) induces dose- and sex-dependent mitochondrial morphological changes in VTA dopaminergic neurons. Mitochondrial morphology in VTA dopamine neurons was analyzed in mice treated with saline or METH at 3 mg/kg or 20 mg/kg. Mitochondrial area (A), length (B), width (C), perimeter (D), and roundness (E) were detected after acute METH exposure and decreased dose-dependently in dopamine neurons. Data are shown as individual data points, with box plots indicating the median (black line), mean (red line), and interquartile range; whiskers denote the standard deviation. *p < 0.05, **p < 0.01, ***p < 0.001 vs. saline; #p < 0.05, ##p < 0.01, ###p < 0.001 vs. 3 mg/kg.

We next examined changes in specific mitochondrial dimensions and found a dose-dependent decrease in length (F(2, 624) = 13.3, p < 0.001, Figure 1B), with shorter mitochondria occurring only in dopamine neurons of mice treated with 20 mg/kg (p < 0.001 vs saline; p = 0.004 vs 3 mg/kg). We found an interaction between sex and treatment for mitochondrial width (F(2, 624) = 9.37, p < 0.001), driven by dopamine neurons having smaller mitochondrial cross sections only in female mice in the 20 mg/kg METH group (p < 0.001 vs saline, vs 3 mg/kg, and vs males at 20 mg/kg, Figure 1C). Thus, high METH doses increased the occurrence of mitochondria with smaller dimensions in VTA dopamine neurons, with effects appearing at a lower dose and more consistently in females.

We also analyzed estimated mitochondrial perimeter and found a significant main effect of treatment (F(2, 624) = 22.79, p < 0.001, Figure 1D). The 20 mg/kg neurotoxic dose reduced mitochondrial perimeter in VTA dopamine neurons relative to saline and 3 mg/kg METH treatment (p < 0.001). Across treatments, mitochondrial perimeter was smaller in dopamine neurons from female mice (F(1, 624) = 8.15, p = 0.004).

Finally, we assessed mitochondrial shape using a roundness index and found an interaction between treatment and sex (F(2, 624) = 7.75, p < 0.001, Figure 1E). Interestingly, while METH administration induced a dose-dependent increase in mitochondrial roundness in dopamine neurons of male mice (p = 0.005 vs saline and p = 0.027 vs 3 mg/kg), the opposite effect, a reduction in mitochondrial roundness, was observed in female mice treated with METH at 20 mg/kg (p = 0.045 vs 3 mg/kg and p < 0.001 vs male at 20 mg/kg).

Together, these data show that METH alters mitochondrial morphology in VTA dopamine neurons in a dose- and sex-dependent manner. The predominance of smaller mitochondria in dopamine neurons suggests increased fragmentation, particularly at the neurotoxic METH dose. Across all parameters, female mice showed pronounced changes in mitochondrial morphology, indicating a greater response to METH-induced mitochondrial remodeling and highlighting the need for further investigation.

### Morphological Changes Induced by Acute Methamphetamine Exposure Are Absent in Non-Dopaminergic Mitochondria

Because METH readily enters dopamine neurons through the dopamine transporter (DAT), it is thought to primarily affect dopamine-producing cells ^13^. To determine whether the mitochondrial morphological changes observed in our experiments were specific to dopaminergic neurons or reflected broader effects in the VTA, we applied our mitochondrial morphometric analysis to nearby non-dopaminergic neurons. After two-way ANOVA, no changes were detected on area (treatment: F(2, 174) = 2.118, p = 0.12; sex: F(1,174) = 1.586, p = 0.21, Figure 2A), length (treatment: F(2, 174) = 1.527, p = 0.22; sex: F(1,174) = 0.35, p = 0.55, Figure 2B), width (treatment F(2, 174) = 2.867, p = 0.06; sex: F(1,174) = 1.193, p = 0.27, Figure 2C), or perimeter (treatment F(2, 174) = 2.371, p = 0.09; sex: F(1,174) = 0.0078, p = 0.93, Figure 2E). Mitochondrial roundness index in non-dopaminergic cells also remained unaffected (treatment F(2, 174) = 0.159, p = 0.85; sex: F(1,174) = 0.451, p = 0.5, Figure 2D). Although dopaminergic neurons showed marked morphometric changes, mitochondria in neighboring VTA non-dopaminergic neurons were largely unaffected by METH. This suggests that METH-induced mitochondrial morphological changes within the VTA are specific to dopaminergic neurons at least in the early stages of exposure.

**Figure 2.**
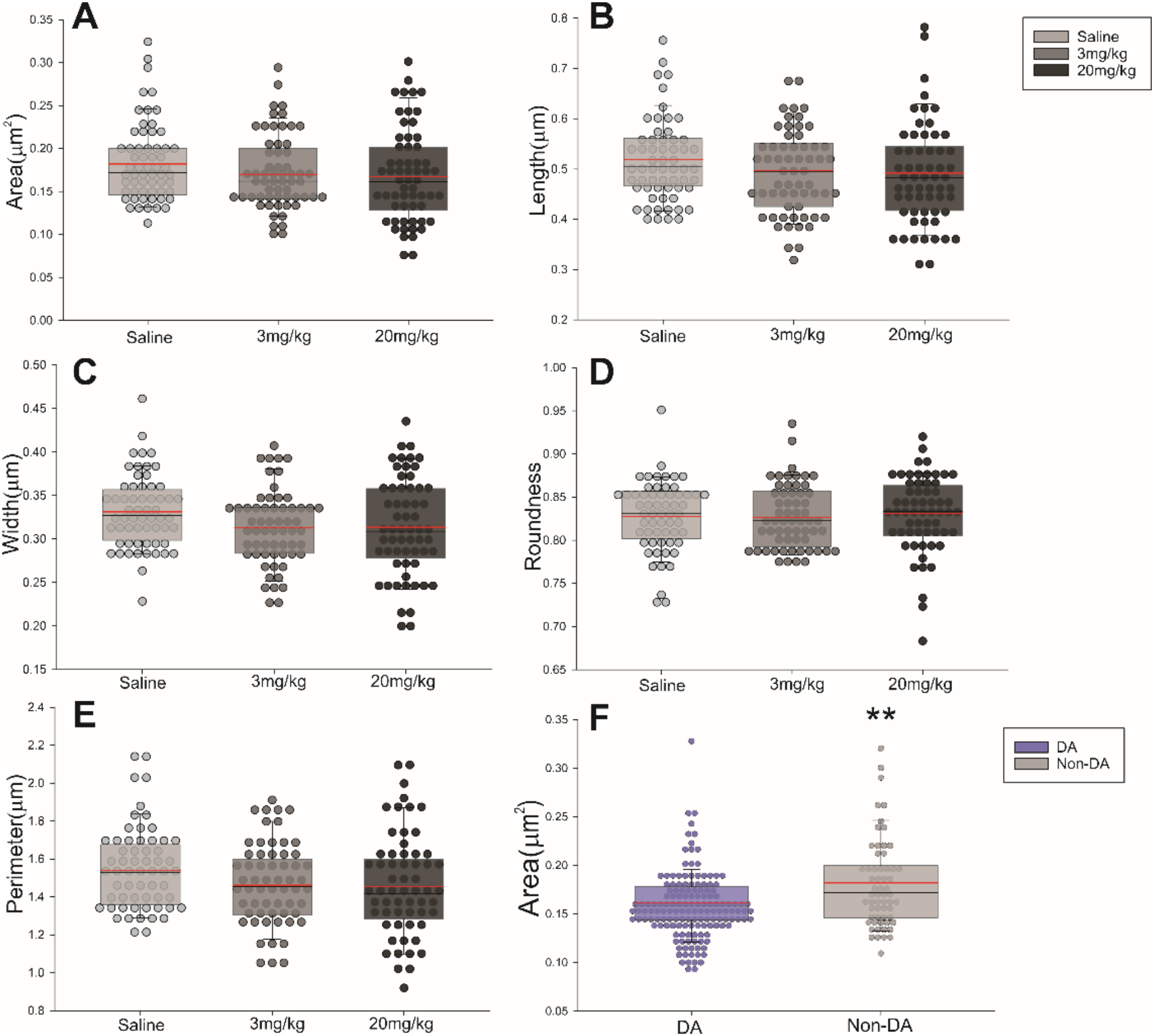
Methamphetamine does not alter mitochondrial morphology in non-dopaminergic VTA neurons, which have larger baseline mitochondria than dopaminergic neurons. Mitochondrial morphology was assessed in non-dopaminergic VTA neurons from mice after saline or METH treatment at 3 mg/kg or 20 mg/kg (A-E). No changes were observed in any parameter analyzed. Mitochondria in non-dopaminergic neurons have a larger area than those in DA neurons (F). Data are shown as individual data points with box plots indicating median (black line) and mean (red line); color shading denotes treatment dose (A–E) or cell type (F). **p < 0.01 vs. DA neurons.

### Differences in Mitochondrial Size Between VTA Dopaminergic and Non-Dopaminergic Neurons

To test whether distinct neuronal populations within the VTA have fundamental structural differences in their mitochondrial morphology, we compared baseline mitochondrial size in saline-treated subjects. Specifically, we compared the mitochondrial area in dopaminergic neurons with that in nearby non-dopaminergic neurons. Mitochondria in VTA dopamine neurons had a significantly smaller mean area (0.162 ± 0.003 μm², n = 150) than those in adjacent non-dopaminergic neurons (0.182 ± 0.006 μm², n = 60; *t* (85.98) = -3.127, *p* = 0.002, Figure 2F). This aligns with previous reports of smaller mitochondrial size in the adjacent substantia nigra (SN) dopamine neurons compared with no-dopamine SN neurons ^17^.

### Methamphetamine Alters Dopamine Neuron Soma Morphology in a Dose- and Sex-Dependent Manner

Because changes in mitochondrial content and morphology are linked to changes in dopamine neuron size, we next examined whether METH exposure altered the size of the VTA dopamine neuron cell body itself, in addition to its effects on mitochondrial morphology. We detected significant main effects of treatment (F(2, 402) = 27.12, p < 0.001) and sex (F(1, 402) = 50.43, p < 0.001), along with a significant interaction between the two factors (F(2, 402) = 3.81, p = 0.023) on dopamine neuron soma size. In male and female mice, VTA dopamine soma area was significantly reduced at both the psychostimulant dose of 3 mg/kg (p = 0.002 vs. saline) and the neurotoxic dose of 20 mg/kg (p < 0.001 vs. saline). We observed that male dopamine neurons had significantly larger soma area than females in all experimental groups (saline, p = 0.007; 3 mg/kg, p = 0.001; and 20 mg/kg, p < 0.001; Figure 3A).

**Figure 3.**
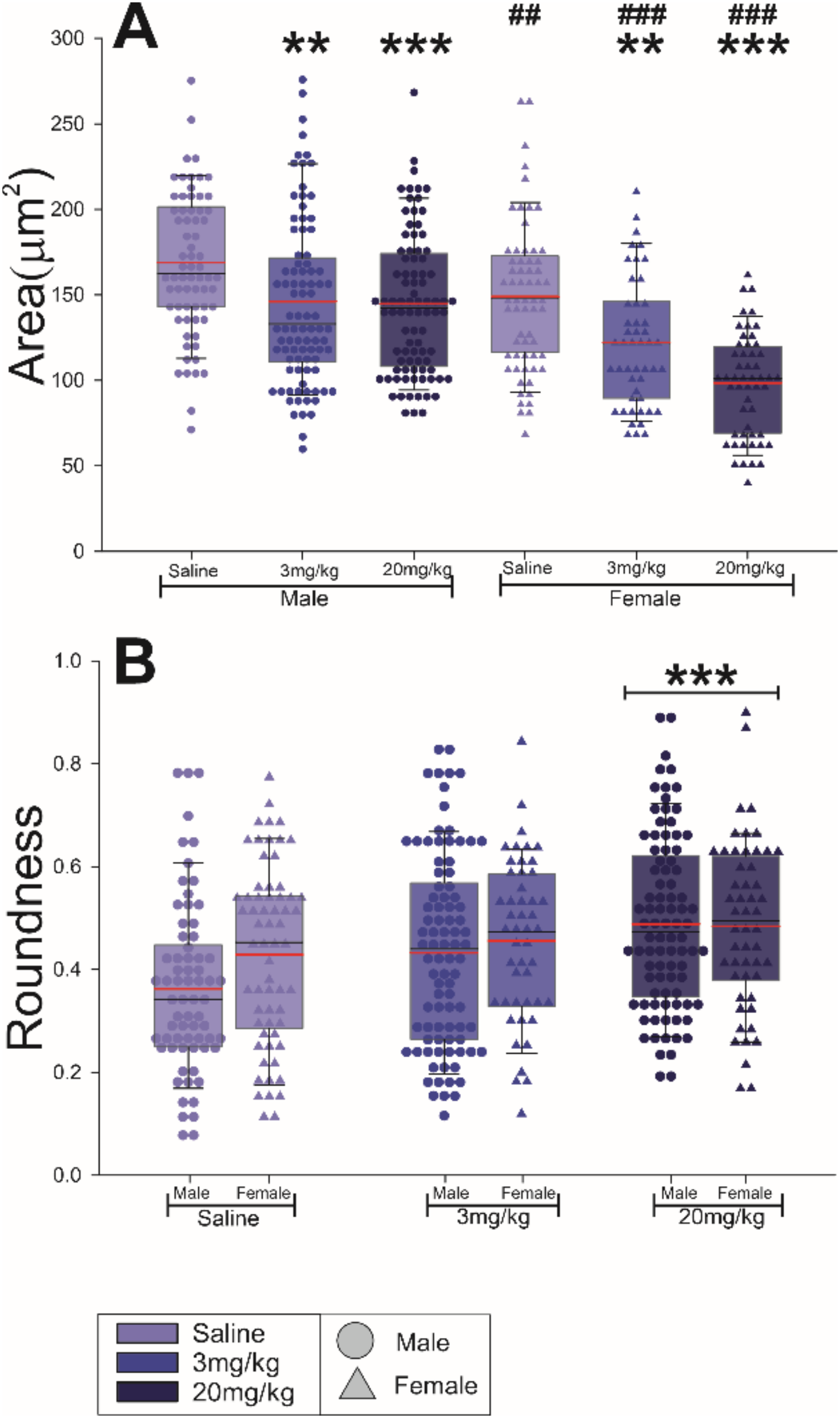
Methamphetamine exposure produces smaller, rounder dopamine neuron cell bodies in a dose- and sex-dependent manner. Soma morphology was assessed in ventral tegmental area (VTA) dopamine neurons in mice after saline or METH treatment at 3 mg/kg or 20 mg/kg. Soma size decreased in dopamine neurons in males and females (A), while neuron shape became rounder with METH treatment. Data are shown as individual data points with box plots indicating median (black line) and mean (red line). **p < 0.01, ***p < 0.001 vs. saline; ##p < 0.01, ###p < 0.001 vs. male.

We then analyzed changes in dopamine neuron soma shape by estimating roundness after METH exposure. Our analysis detected only a significant main effect of treatment (F(2, 402) = 9.196, p < 0.001, Figure 3B), independent of sex (F(1, 402) = 2.681, p = 0.102). Soma roundness increased significantly after both the psychostimulant dose of 3 mg/kg (p = 0.048 vs. saline) and the neurotoxic dose of 20 mg/kg (p < 0.001 vs. saline).

Taken together, these findings show that METH exposure alters dopamine neuron soma morphology at both the psychostimulant and neurotoxic doses, producing smaller, rounder cell bodies. However, the two parameters diverged in their sensitivity to sex: soma size reduction was sex-dependent, with females showing a more pronounced decrease at the neurotoxic dose, whereas the shift toward a rounder soma shape occurred similarly in both sexes. This pattern parallels the mitochondrial morphology changes described above, suggesting that METH-induced structural remodeling extends beyond the mitochondria themselves to the broader architecture of the dopamine neuron cell body.

## DISCUSSION

This study is the first to examine how acute METH exposure affects mitochondrial morphology in midbrain VTA neurons. We focused on differences in susceptibility between dopaminergic and non-dopaminergic neurons, addressing a key gap in understanding METH’s early effects on distinct VTA neuronal populations. Our main findings show that small, rounded mitochondria increase with METH dose, suggesting greater fragmentation in VTA dopamine neurons.

### Acute Methamphetamine Toxicity is Strictly Confined to Dopaminergic Neurons

In our experiments, we did not detect morphometric changes in VTA non-dopaminergic neurons near dopamine neurons with higher mitochondrial fragmentation, suggesting that early acute effects of METH affect dopaminergic neurons more than non-dopaminergic neurons within the VTA. This cell specificity strongly supports the known mechanisms underlying the neurotoxic effects of METH. As a substrate of the dopamine transporter (DAT), METH can easily enter dopaminergic cells compared with free diffusion in other neuronal populations ^2^. We therefore hypothesize that dopamine-secreting neurons in the VTA are specifically susceptible to METH-induced mitochondrial dysfunction and fission, while neighboring GABAergic and glutamatergic neurons, which lack DAT and endogenous dopamine ^18^, should be initially largely spared. Our data suggest that METH effects on mitochondrial morphology could lead to faster intracellular changes at the mitochondrial and cellular level observed in dopamine neurons ^8,14^.

Previously, we showed that chronic METH self-administration exposure increases mitochondrial respiratory metabolism and decreases the antioxidant pool in the mesolimbic pathway ^8^. However, in our previous study, we could not confirm that these effects were exclusively derived from METH acting on dopamine neurons, although we detected decreased VTA dopamine neuron firing activity ^8^. Our current results indicate that even acute exposure to high doses of METH can alter mitochondrial dynamics, inducing fragmentation for up to a week after exposure, exclusively in dopamine neurons.

The absence of DAT in non-dopaminergic neurons limits METH entry into these neurons, explaining why their mitochondria resist this oxidative attack. This requirement for DAT-mediated uptake to achieve cell-type-specific toxicity is well established, as with classical dopaminergic neurotoxins used in PD research models. For instance, research done in vitro using mesencephalic cell culture models has shown that the active form of MPTP (i.e., MPP+) neurotoxic metabolite undergoes active transport via DAT for accumulation and subsequent neuronal cell death. In the presence of DAT inhibitors, no toxicity is observed ^19^. In addition, 6-hydroxydopamine (6-OHDA), a neurotoxin, follows the same DAT-dependent mechanism, selectively damaging dopaminergic neurons. Importantly, consistent with our METH study, 6-OHDA neurotoxicity results in sex-dependent mitochondrial dysfunction. However, the effects of 6-OHDA are stronger in male dopamine neurons than in females ^20^.

### Female Susceptibility and Adaptive Mitochondrial Remodeling

The sex differences detected in our study are perhaps most novel and intriguing. Both sexes experienced mitochondrial fragmentation with the high 20 mg/kg treatment. However, females showed a significantly greater decrease in mitochondrial size than males across multiple morphological parameters, including area, length, and width. Moreover, the lower treatment concentration of 3 mg/kg was sufficient to significantly reduce mitochondrial area, length, and width in female mice, whereas in males, comparable structural alterations were observed only at the higher, neurotoxic dose. These pronounced neuronal modifications in female subjects represent an intriguing contrast with current knowledge of dopaminergic neurotoxicity. As mentioned above, previous research on neurotoxic compounds targeting dopaminergic neurons, such as MPTP and 6-OHDA, shows that males appear to be highly vulnerable to dopaminergic neuronal damage, whereas females are much less susceptible ^20,21^.

Our observations on mitochondrial female sensitivity to METH were unrelated to a general toxic sensitivity. Over the 7 days of the experiment, the 20 mg/kg dose was extremely toxic to males, necessitating the replacement of two male specimens and close monitoring to ensure the animals’ well-being a week after exposure. No mortalities occurred in the female group. The extensive mitochondrial fragmentation observed in female neurons likely reflects not only severe damage but also a strong adaptive response. In fact, studies of the physiological processes underlying mitochondrial function in the brain indicate that females naturally have a significant advantage in dealing with cellular stress ^22^. Mitochondria in the female brain have a much higher rate of oxidative phosphorylation; thus, they produce ATP more efficiently and leak less ROS ^23^. In addition, female brain mitochondria exhibit a much stronger antioxidant network: their glutathione levels are elevated, and they contain higher levels of superoxide dismutase and glutathione peroxidase. These biochemical changes confer increased resistance to metabolic damage and enable them to quickly compensate for dopamine-induced oxidative stress ^24,25^.

In contrast, however, the male mitochondria underwent less pronounced morphological changes, which could be interpreted as a lack of adaptation. There is a strong probability that, in males, METH-induced neuronal injury becomes so overwhelming that adaptive mitochondrial dynamics cannot occur within the cell, thereby inhibiting the necessary emergency fusion-fission process ^4,26,27^. This also could explain the increase in VTA dopamine neuron mitochondrial roundness we found exclusively in males.

### Cell-type Mitochondrial Morphological Differences in the VTA

Treatment effects aside, our results also show inherent differences in mitochondrial size across the cell types analyzed. When we compared data from saline-treated animals across sample groups, the mean mitochondrial size in VTA dopaminergic neurons was smaller than that in adjacent non-dopaminergic neurons. Our observations are consistent with previous reports in the literature on the average size of VTA dopamine (0.162 ± 0.003 μm²) and non-dopamine (0.182 ± 0.006 μm²) neurons ^17^. Other studies have examined mitochondrial size variability across the entire dopaminergic system, showing that it is highly heterogeneous among neuron types. Chandra et al., showed that within the nucleus accumbens (NAc), which receives most of the projection from the VTA dopamine neurons, mitochondrial size is also dichotomous in two different populations of medium spiny neurons (MSNs)^28^. Mitochondria in D2-MSN dendrites were smaller (1.5 to 3.0 μm long) than those in D1-MSN dendrites, which had larger mitochondria (3.0 to 6.0 μm long). Chandra et al., concluded that the observed size differences are mediated by differential expression of the fusion protein OPA1.

The striatum results provide insights into an important biological phenomenon consistent with our midbrain findings: baseline mitochondrial structures differ among neuronal types. As demonstrated by our study and supported by other findings ^17^ Dopaminergic neurons in the VTA region exhibit lower baseline mitochondrial mass and area than their counterparts. A lower baseline mitochondrial mass may make dopaminergic neurons more susceptible to negative consequences. Due to their lower bioenergetic threshold, they are highly predisposed to the overwhelming oxidative damage caused by METH.

### Structural Plasticity of the Dopamine Neuron Soma Following Methamphetamine Exposure

Beyond the mitochondrial fragmentation described above, our results also showed that METH exposure alters dopamine neuron soma size and shape, producing smaller, rounder cell bodies in a dose-dependent manner. This somatic remodeling parallels findings from other classes of addictive drugs. Chronic morphine exposure has been shown to produce an approximately 25% reduction in the cross-sectional area and perimeter of VTA dopamine neurons specifically, an effect notably absent in adjacent non-dopaminergic VTA neurons ^29^, a cell-type specificity that closely mirrors our own findings. Subsequent work identified that this opioid-induced soma shrinkage is mediated by downregulation of IRS2-AKT signaling and reduced mTORC2 activity within VTA dopamine neurons, and that this structural change is functionally coupled to increased neural excitability and decreased dopamine output to downstream targets ^30^. These findings raise the possibility that METH-induced somatic shrinkage observed in our study may engage growth and atrophy signaling pathways, and that these morphological changes could have comparable functional consequences for dopaminergic transmission, which warrants further study.

Our findings also differ from prior work characterizing METH-induced dopaminergic degeneration using amino-cupric-silver histochemistry, a technique that identifies dying neurons through silver precipitation in damaged subcellular structures rather than quantifying graded morphological change ^31^. This binary degeneration readout is not designed to capture sub-lethal structural changes in neurons that survive METH exposure. Our fluorescence-based, cryoprotected tissue preparation and continuous morphometric analysis instead detected graded, dose-dependent reductions in soma size and shape within the surviving neuronal population, suggesting these approaches may capture distinct, though potentially related, stages of the dopaminergic response to METH.

Interestingly, the sex-dependent pattern we observed in soma area, with females showing a more pronounced reduction than males at the neurotoxic dose, adds to a growing literature suggesting that male and female dopamine neurons follow distinct trajectories of vulnerability to METH. Female mice have been reported to be resistant to chronic METH-induced degeneration of substantia nigra dopamine neurons, an effect linked to sex differences in monoamine oxidase-dependent mitochondrial oxidant stress ^32^. Although resistance to long-term degeneration and a stronger acute structural response may initially appear contradictory, these findings may instead reflect two manifestations of the same underlying phenomenon we propose for mitochondrial fragmentation: female dopamine neurons may undergo a more active, adaptive structural remodeling in response to acute oxidative stress, potentially reducing the likelihood of progression to frank degeneration over longer exposure timelines.

## LIMITATIONS

We quantified mitochondrial morphology using 2D analysis, which reliably detects severe fragmentation and overall shape changes but assumes planarity and cannot capture true mitochondrial volume. This is particularly relevant to the roundness metric: a cylindrical mitochondrion oriented along the Z-axis will appear rounded in a 2D projection regardless of its actual shape. The elevated roundness we observed in males could therefore partly reflect differences in mitochondrial orientation within the soma rather than fission alone, a distinction that 3D imaging will need to resolve.

A second limitation is the acute exposure regimen used. We used an acute high dose to model toxic overload, a regimen well suited to isolating sex-specific morphological responses but not representative of the chronic, repetitive pattern typical of human METH use. Chronic METH self-administration in mice lowers glutathione levels and increases mitochondrial oxygen consumption in the mesolimbic system ^8^. This is important since treatment duration itself shapes mitochondrial morphology. Sustained oxidative stress can drive a compensatory hyperfused state in which mitochondria elongate to share resources and dilute damaged proteins ^33^. However, this state eventually collapses under continued oxidative load, disrupting electron transport and cell function ^34,35^. Whether our observations on smaller mitochondrial size after METH exposure persist, reverse, or transition through a hyperfused phase under chronic exposure remains unknown and is an important direction for future work.

## CONCLUSIONS

METH exposure disrupts dopaminergic transmission and promotes oxidative stress, but its effects on mitochondrial and cellular morphology in specific VTA neuronal populations have not been characterized until now. Our study established an imaging pipeline to quantify mitochondrial and somatic structure in defined dopaminergic and non-dopaminergic neurons and applied it to demonstrate that acute METH exposure drives measurable, cell-type-specific structural remodeling in VTA dopamine neurons.

Quantitative analysis revealed two converging structural changes. First, METH exposure reduced mitochondrial size-related parameters and increased roundness, consistent with a shift toward mitochondrial fragmentation. Second, dopamine neuron somata also became smaller and rounder in a dose-dependent manner, a change absent or minimal in non-dopaminergic VTA neurons, mirroring the cell-type specificity observed at the mitochondrial level. Both findings support the hypothesis that dopaminergic neurons are especially vulnerable to METH-induced oxidative stress, likely reflecting their elevated metabolic demand and baseline sensitivity to oxidative damage. Notably, mitochondrial fragmentation was more pronounced in female dopamine neurons, and soma shrinkage was more evident in females at the neurotoxic dose. Whether these sex differences reflect an adaptive response or persistent vulnerability remains unclear and warrants further study.

Our study then provides first evidence that acute METH-induced neurotoxicity is accompanied by coordinated structural changes at both the mitochondrial and cellular levels in VTA dopamine neurons and establishes a methodological framework for future cell-type-specific studies of neuronal morphology. Because this study examined static structural parameters after acute exposure, future work should pair these morphological measures with functional assessments of mitochondrial activity, oxidative stress, and mitophagy, and should extend this approach to chronic METH exposure. Prior work from our lab found that chronic METH self-administration reduced glutathione levels and increased mitochondrial respiratory metabolism in the mesolimbic dopamine pathway, alongside increased low-firing dopamine neurons with erratic burst activity ^8^. But that study was conducted only in male mice. Determining whether chronic METH self-administration produces similar mitochondrial and somatic remodeling, and whether respiratory function is differentially affected in the female brain, is an important next step.

## Notes

### Competing Interest Statement

The authors have declared no competing interest.

### Funding

- NIH Common Fund: DA049719-05

